# DMT and breathwork have a shared neurophenomenology

**DOI:** 10.64898/2026.12.08.772223

**Authors:** Evan Lewis-Healey, Tomás D’Amelio, Guy Fincham, Carla Pallavicini, Federico Cavanna, Laura Alethia De La Fuente, Debora Copa, Stephanie Müller, Nicolás Bruno, Enzo Tagliazucchi, Ruben Laukkonen, Pedro Mediano, Tristan Bekinschtein

## Abstract

Altered states of consciousness (ASCs) can be induced by a range of pharmacological and non-pharmacological means, including psychedelics and breathwork. But to what extent is there a shared experiential and neural profile across distinct ASCs? To test this, we analysed the similarities and distinctions between ASC-induction through inhaled (smoked) freebase N,N-Dimethyltryptamine (DMT; dataset A), a potent and fast-acting psychedelic, and high-ventilation breathwork (dataset B). We characterised dynamic phenomenological changes on a range of experiential constructs using Temporal Experience Tracing (TET), and neurophysiological changes using electroencephalography (EEG). Data-reduction techniques revealed two distinct experience clusters in both datasets, one of which had properties associated with the psychedelic state (i.e., psychedelic-like). These experience clusters were neurally distinct in both univariate (statistical) and multivariate (decoding) analyses, with permutation entropy most consistently predictive of psychedelic-like phenomenology across both ASCs. Remarkably, cross-decoding, in which a classifier is trained on one dataset and tested on the other, performed modestly but significantly above chance (AUC ≈ 0.55), suggesting a shared neural signature of psychedelic-like phenomenology across both breathwork and DMT. Our findings have implications for the study of psychedelic states within the neuroscience of consciousness, and support the notion that breathwork can induce neurophenomenological states with clinical utility.

## INTRODUCTION

To what extent do distinct altered states of consciousness (ASCs) share convergence at the subjective and neural levels? This question is at the core of brain-to-experience mapping, and the infamous quest for the neural correlates of consciousness (Koch et al., 2016). Evidence has shown that distinct routes to unconsciousness, such as anaesthesia and disorders of consciousness (DoCs), share overlapping neurobiological mechanisms (Luppi et al., 2022). However, the picture is less clear when investigating experientially-rich ASCs, where the contents of consciousness remains, such as induced by breathwork and psychedelics. The presence and complexity of subjective experience within these states requires rigorous neurophenomenological approaches (Varela, 1996) – simultaneously studying both neural and experiential changes (Timmermann et al., 2023a).

Previous theoretical work has proposed that distinct ASCs may have overlapping experiential features (Carhart-Harris and Friston, 2019; Millière et al., 2018). For example, advanced meditation practitioners can induce selfless states (Berkovich-Ohana et al., 2013; Dor-Ziderman et al., 2013; Nave et al., 2021), while an overarching finding within psychedelic experiences is ego-dissolution (Deane, 2020; Letheby and Gerrans, 2017; Millière, 2020; Nour et al., 2016). The shared underpinnings of these aspects of psychedelics and meditation are grounded in alterations of experience. Unveiling which convergent neurobiological mechanisms are responsible for these overlapping phenomenological states within distinct ASCs remains a critical challenge.

Recent efforts have begun to tackle this question; Moujaes et al. (2023) investigated the potential convergent neural correlates of hypnosis, meditation, psilocybin, and LSD as distinct means to induce an ASC. Using fMRI data, the researchers found partial overlap between the altered functional connectivity profiles of the psychedelic states, yet no fully concordant functional connectivity profiles across all four ASCs. The study is a positive step forward in advancing the neuroscience of ASCs as it utilised multivariate approaches to characterise and decode distinct ASCs. Despite this, it lacked rigorous methodologies to more comprehensively capture the experience states induced by each modality, leading to relatively crude assumptions about the phenomenological overlap between these ASCs. Multivariate decoding has previously proven useful in discriminating states of consciousness (Engemann et al., 2018; Frohlich et al., 2022; Sitt et al., 2014), whereby (multivariate) neural data is used to classify whether a participant is conscious or unconscious. A recent study utilised this approach to decode phenomenological substates induced through meditation, finding that Lempel-Ziv complexity in combination with beta power could significantly discriminate selfless states during meditation (Röhr et al., 2026), highlighting the advantages of multivariate decoding.

We build on these studies to investigate the potential convergent neurophenomenological profiles of two distinct ASCs; high-ventilation breathwork (hereby, breathwork) and the psychedelic N,N-Dimethyltryptamine (DMT). We utilise two distinct datasets (previously analysed: D’Amelio et al., 2026; Lewis-Healey et al., 2026b, 2024) and build on the idea that breathwork can induce experiences similar to those of psychedelics (Bahi et al., 2024; Fincham et al., 2026b, 2023; Havenith et al., 2025; Porter et al., 2026; Puente et al., 2014; Rock et al., 2015), and that these experiences are associated with neural correlates of the psychedelic state (i.e., an increase in Lempel-Ziv complexity (LZc); Lewis-Healey et al., 2024; Mediano et al., 2024; Schartner et al., 2017; Timmermann et al., 2023b, 2019). These two datasets are well suited for neurophenomenological analysis, as both incorporate multidimensional, time-resolved measures of subjective experience, thereby facilitating the integration of temporally fine-grained neural data with corresponding phenomenological dynamics. Broadly, we ask the question: to what extent do these distinct ASCs share a generalisable and overlapping neurophenomenological profile? To address this, we apply both univariate and multivariate neurophenomenological analyses to reveal the similarities and differences in phenomenological substates across these distinct ASCs. *k*-means clustering is applied to the phenomenological data separately on both datasets (see Methods), revealing multidimensional psychedelic-like phenomenology across both breathwork and DMT. Applying this data-reduction technique narrows the methodological distance between these distinct ASCs (Lutz and Thompson, 2003), as both altered states can be represented in similar phenomenological state spaces. Following this, a univariate approach is applied to investigate the potential convergent EEG correlates of these psychedelic-like contents under breathwork and DMT. Further to this, multivariate decoding is also applied to investigate the non-linear and potentially synergistic relationships between neurophysiological dynamics and the contents of consciousness (i.e., phenomenological clusters) induced through breathwork and DMT.

## RESULTS

For both datasets, we collected Temporal Experience Tracing (TET) data, whereby participants retrospectively trace the intensity of an induced altered state of consciousness (ASC) over time on a variety of distinct phenomenological dimensions. For the purpose of dimensionality reduction, we applied *k*-means clustering on the N,N-dimethyltryptamine (DMT) TET data (as previously applied on the breathwork data in Lewis-Healey et al., 2024) to extract multidimensional clusters (or substates) of experience (see Figure 1A). As hypothesised, we found two as the optimal cluster solution (Calinski and Harabasz, 1974) for the DMT TET data. Clusters were of unequal sizes (661 data points in cluster one; 1,463 data points in cluster two). Cluster two was significantly lower than cluster one in all phenomenological dimensions (all *p*<0.001) except Bliss (*p*=0.052) and Pleasantness (*p*=0.98). Mixed model results can be found in Table S1, and distributions of the data points for each cluster can be found in Figure 2A.

**Figure 1:**
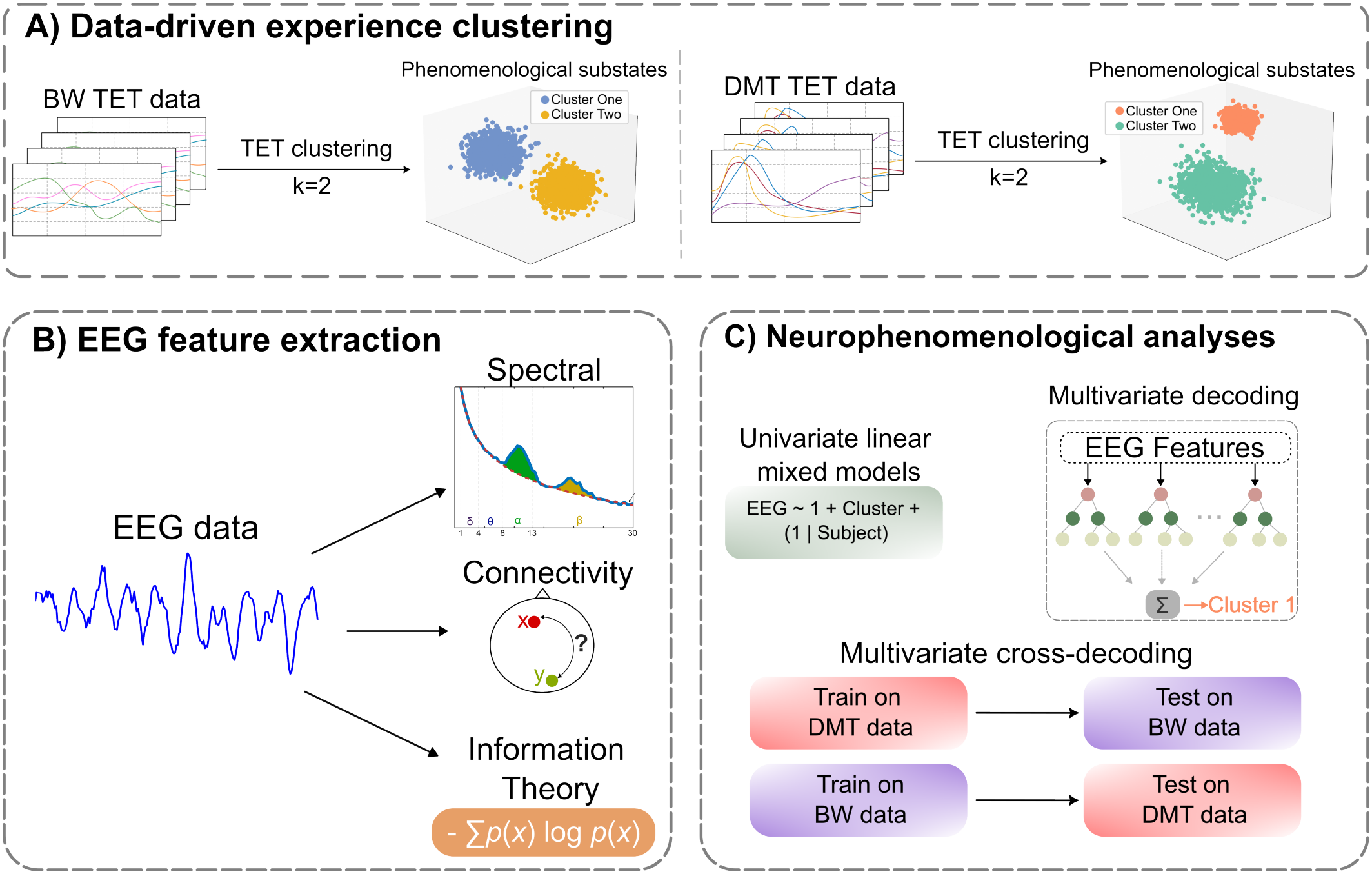
A schematic of the methodology and analyses. **(A)** K-means clustering was applied on the phenomenological Temporal Experience Tracing (TET) data on DMT and breathwork datasets separately. This resulted in two multidimensional phenomenological clusters within each dataset. **(B)** A variety of neural features were computed on the EEG data collected within both datasets. These features are categorised into (i) spectral, (ii) connectivity, and (iii) information theory measures. **(C)** A variety of neurophenomenological analyses were conducted: (i) Linear mixed models were computed to investigate EEG feature differences between phenomenological clusters (within-ASCs) at the univariate level; (ii) Multivariate decoding was used to investigate to what extent EEG features can predict phenomenological clusters (within-ASCs); (iii) Cross-decoding (between-ASCs) was applied whereby an XGBoost decoding model was trained on neurophenomenological data from one dataset and validated on the opposing dataset. All of these analyses purport to investigate the neurophenomenological similarities and differences between breathwork and DMT.

**Figure 2:**
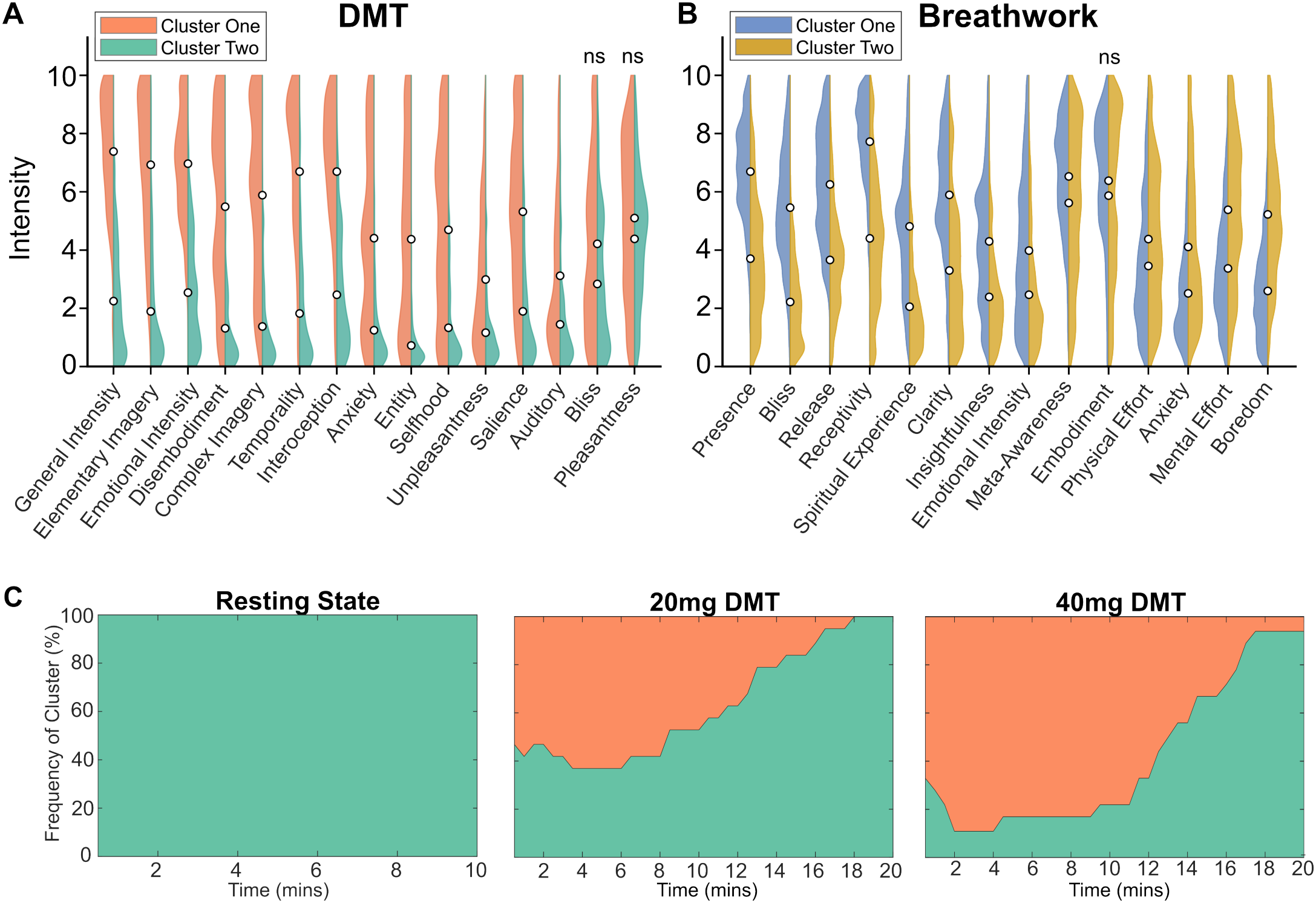
K-means clustering of Temporal Experience Tracing (TET) phenomenological data during DMT reveals psychedelic cluster. **(A)** TET data distribution for each phenomenological cluster within DMT. Only Bliss and Pleasantness were not significantly different between clusters (p>0.05). **(B)** TET data distribution for each phenomenological cluster within breathwork. Only (dis)embodiment was not significantly different between clusters (*p*>0.05). Full results of this clustering can be found in (Lewis-Healey et al., 2024). **(C)** Sandbox plots depicting the frequency of each cluster occurring in the resting-state (RS), 20mg, and 40mg conditions by time. 100% of the RS condition was composed of cluster two. This highlights the k-means clustering algorithm successfully extracted psychedelic phenomenology from the TET data.

Investigating the relationship between cluster prevalence and conditions, resting-state (RS) phenomenological data was entirely composed of cluster two (Figure 2C). It was therefore not possible to compute a likelihood odds ratio on cluster prevalence between DMT and RS conditions, as cluster one was only associated with the DMT-state. Comparing doses, cluster one was 2.43 times (95% CI: [1.91, 2.95]) more likely to appear in the 40 mg dose compared to the 20 mg dose. When ignoring dose and evaluating the difference between the first 10 minutes and second 10 minutes of the DMT condition, cluster one was

6.79 times (95% CI: [5.20, 8.37]) more likely to appear in the first 10 minutes than the second 10 minutes compared to cluster two. Subdividing this into separate doses, cluster one was 6.68 times (95% CI: [4.39, 8.97]) more likely to appear in the first 10 minutes than the second 10 minutes compared to cluster two in the 20 mg dose, and 9.20 times (95% CI: [5.74, 12.65]) more likely in the 40 mg dose. Based on this, we ascribe cluster one as phenomenologically psychedelic as it is (i) higher in intensity in psychedelic-state dimensions of experience (Figure 2A), (ii) more strongly associated with the 40 mg dose compared to the 20 mg dose, and (iii) more strongly associated with the first phase of the DMT condition. These results support our primary hypotheses regarding phenomenological clustering, and therefore highlight the relative success of *k*-means clustering as a data-driven way to extract multidimensional phenomenological substates induced by DMT (and other ASCs).

### Information theory metrics most consistently distinct between phenomenological clusters and across ASCs

Based on the above clustering analysis, and previous clustering analysis conducted in (Lewis-Healey et al., 2024), it was investigated whether there are overlapping neural similarities across ASCs. This is based on the notion that: (i) cluster one of the breathwork dataset was appraised as ‘psychedelic-like’ due to its relatively higher intensities of Bliss, Insightfulness, and Spiritual Experience, dimensions related to Oceanic Boundlessness (see Figure 2B and Roseman et al., 2018), and (ii) cluster one of the DMT dataset was strongly associated with phenomenological changes induced through DMT, and therefore can be viewed as phenomenologically psychedelic. We computed a variety of neural features on the EEG data of both datasets, with the features belonging to distinct families (Information Theory: Permutation entropy (PE), Lempel-Ziv complexity (LZc); Spectral: Oscillatory power in the canonical frequency bands (*δ*:1-4Hz, *θ*: 4-8Hz, *α*: 8-13Hz, *β*:13-30Hz) and the aperiodic offset and exponent; Connectivity: weighted phase lag index (wPLI) in the canonical frequency bands, weighted symbolic mutual information (wSMI) with embedding delays of 1, 2, 4, and 8). Linear mixed models were then computed to compare cluster differences in each neural feature for both datasets. All information theory features were significantly different between clusters for both DMT and breathwork, with all metrics higher in the psychedelic-like cluster across ASCs (with the exception of PE-8, which was lower in the psychedelic-like phenomenological cluster in the DMT dataset). For spectral features, only alpha was significantly different between clusters for the DMT dataset, whereas delta, the offset, and the exponent were significantly different between clusters for breathwork, while oscillatory alpha did not survive FDR correction (*p*=0.052). Within the connectivity family, wPLI in delta, wPLI in alpha, and wSMI at embedding delays 1, 4, and 8 were significantly different between clusters for the DMT dataset, whereas only wPLI in theta was significantly different between clusters for breathwork. Similarity in ranking of the coefficients between datasets was assessed with Kendall’s Tau across the 18 features common to both datasets; no significant association was found (*τ*=0.29, *p*=0.096). Neural feature distributions of each phenomenological cluster and ASC are visualised in Figure 3. Full results of all the linear mixed models are reported in Table S2.

**Figure 3:**
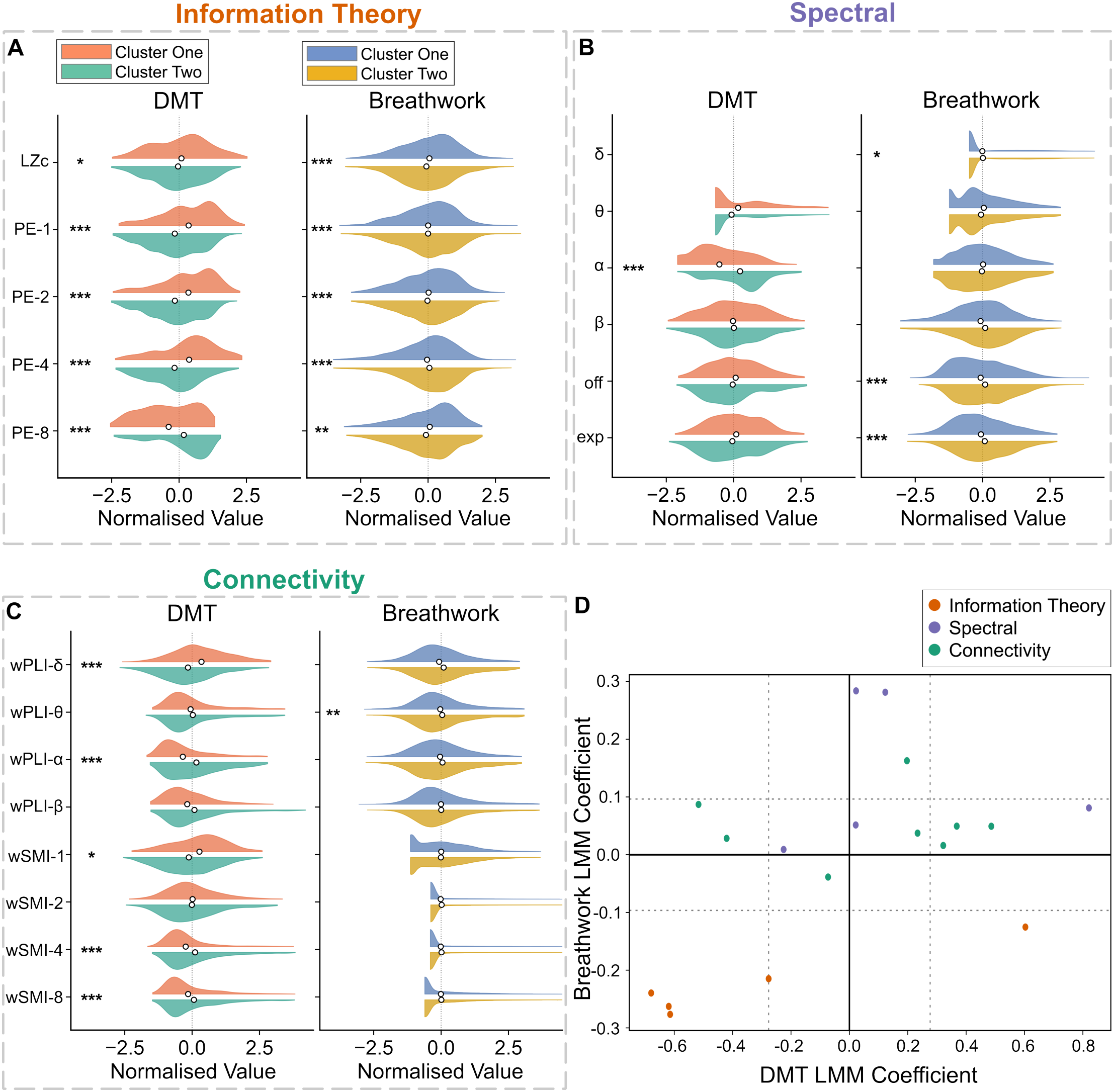
Information theory markers most consistently distinct across phenomenological clusters within distinct altered states of consciousness. Violin plots indicating the distributional differences between clusters and across ASC for each neural feature in **A)** information theory, **B)** spectral, and **C)** connectivity families. **D)** Scatter plot highlighting the strength of association (via linear mixed model coefficients) of each neural feature, separated by family. All information theory markers were significantly different between phenomenological clusters across ASCs. Dashed grey lines signify the threshold of significance. N.b. Delta is missing from the DMT section of panel B, and from the coefficients in panel D, as there was no oscillatory delta activity found within the DMT dataset. *p<0.05; **p<0.01; ***p<0.001.

### Phenomenological clusters are decodable from multivariate neural features

After cleaning the EEG neural features, 14,047 data points were used for the breathwork dataset, and 1,390 data points for the DMT dataset.^1^ There were class imbalances for both datasets: for breathwork, 7,932 data points were classified as cluster one (i.e., psychedelic-like), and 6,115 data points as cluster two; for DMT, 661 data points were classified as cluster one, and 729 data points as cluster two. Using a leave-3-subjects-out (L3SO) approach on the neural feature data, phenomenological clusters could be successfully decoded within the DMT dataset (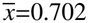, 95% CI: [0.688, 0.715], *p*=0.001), but not the breathwork dataset (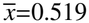, 95% CI: [0.512, 0.526], *p*=0.556). Following this, we applied a within-subject baseline-correction for each neural feature (see Methods), to correct for within-subject neural feature variance. Applying this approach, phenomenological clusters could be decoded above chance for both breathwork (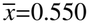, 95% CI: [0.543, 0.557], *p*=0.001) and DMT (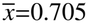, 95% CI: [0.692, 0.719], *p*=0.001). Levene’s test indicated unequal AUC variances between breathwork and DMT (*F*=63.12, *p*<0.001). A Mann-Whitney U test revealed that AUCs were significantly higher for DMT than breathwork (*U*=3058.0, *p*<0.001), indicating that the phenomenological state of participants was more closely tied to a generalisable multivariate neural signature within DMT than within breathwork.

### Permutation entropy most consistently contributes to multivariate decoding accuracy across ASCs

We also investigated which neural features most strongly contributed to decoding using permutation feature importance (PFI) – shuffling each feature group’s values (permutation entropy (PE), Lempel-Ziv complexity (LZc), weighted symbolic mutual information (wSMI), weighted phase lag index (wPLI), Aperiodic, Oscillatory) 100 times per fold. A Levene’s test revealed unequal variances between neural feature group PFI values for both breathwork (*F*=32.40, *p*<0.001) and DMT (*F*=165.28, *p*<0.001). A Kruskal-Wallis test revealed a significant difference between the distributions of PFI values for breathwork 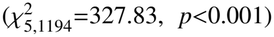 and DMT 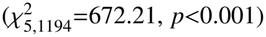. PE features were the most strongly contributing neural feature group for breathwork (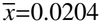, SD=0.0197), followed by LZc (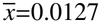, SD=0.0097) and the aperiodic features (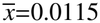, SD=0.0124). For DMT, oscillatory features were the strongest contributor (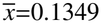, SD=0.0624), ahead of PE (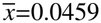, SD=0.0460), with all other feature groups near zero. Post-hoc Bonferroni-corrected Mann-Whitney U tests against PE confirmed that PE PFI values were significantly higher than all other neural feature groups for breathwork (all *p*<0.001), and significantly higher than aperiodic, LZc, wPLI, and wSMI features for DMT (all *p*<0.001), but significantly *lower* than oscillatory features for DMT (*p*<0.001). Distributions for both sets of PFI values can be found in Figure 4C&D.

**Figure 4:**
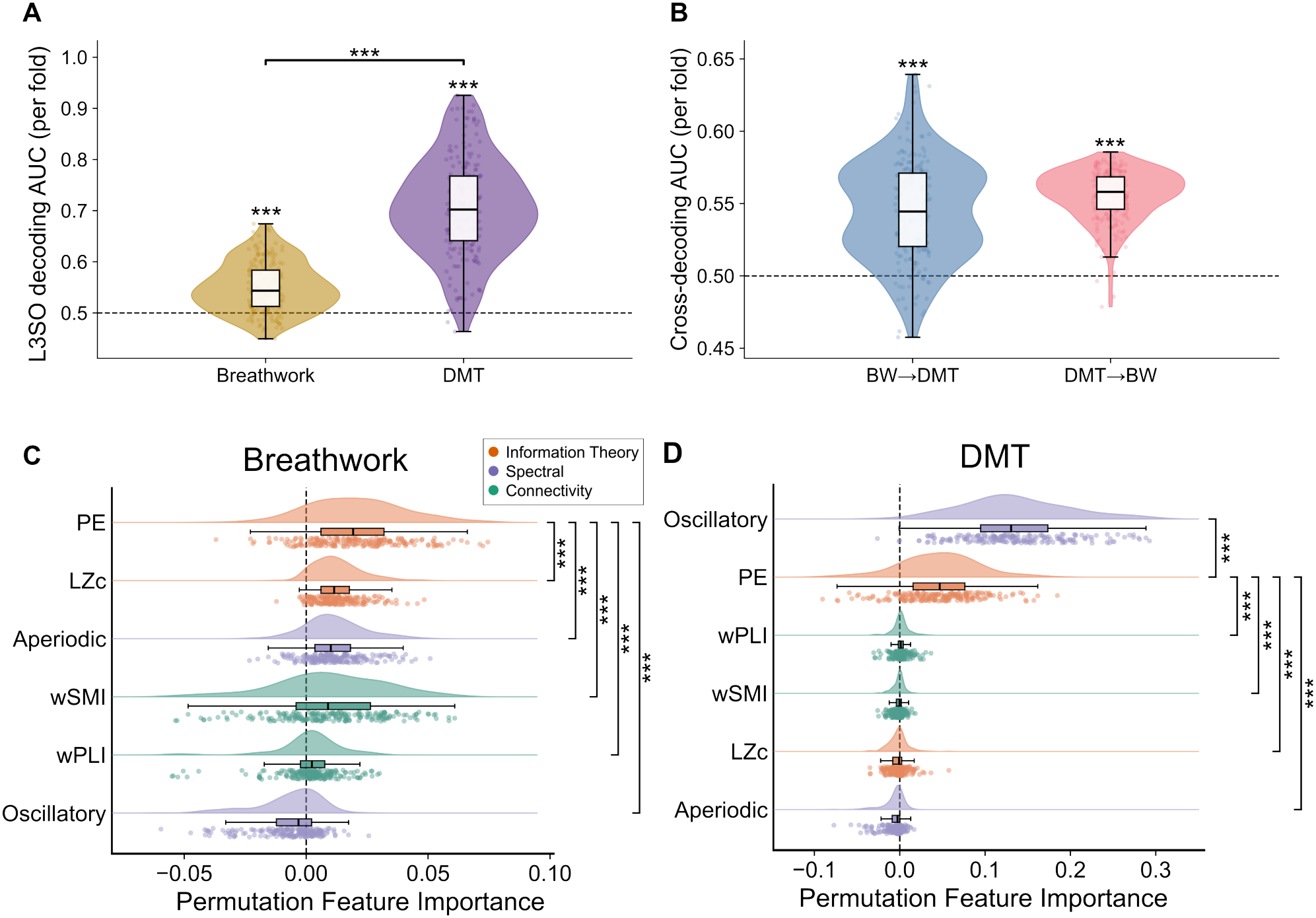
Multivariate decoding reveals a shared neural signature of psychedelic(-like) phenomenology across breathwork and DMT. **A)** Area under the curve (AUC) distributions (200 folds) for leave-3-subjects-out (L3SO) multivariate decoding of phenomenological cluster based on 19 neural features for breathwork and 19 neural features for DMT. Both distributions were significantly different from the null, and the DMT AUC distribution was significantly higher than breathwork, indicating a more consistent generalisable neural signature of psychedelic phenomenology. **B)** AUC distributions for cross-decoding (training on breathwork data and testing on DMT data and vice-versa). Both were significantly above the null distribution, indicating that there are neural commonalities in psychedelic(-like) phenomenology across breathwork and DMT. **C & D)** Permutation feature importance (PFI) values for L3SO multivariate decoding. Across both ASCs, permutation entropy metrics most consistently contributed to phenomenological cluster decoding. ***p<0.001.

### Cross-decoding reveals a shared neural profile predictive of psychedelic-like experiences across breathwork and DMT

Cross-decoding analyses (i.e., training classifiers on the DMT data and testing on the breathwork data and vice-versa) on non-baseline-corrected neural feature data revealed that the AUC average did not differ from the null distribution when trained on DMT and tested on breathwork, 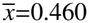, 95% CI: [0.459, 0.461], *p*=0.993. When trained on breathwork and tested on DMT, the observed AUC was below 0.5 (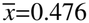, 95% CI: [0.468, 0.484]) yet significantly above the null distribution (*p*=0.013)^2^. When using baseline-corrected neural features, cross-decoding was successful in both directions: trained on breathwork and tested on DMT, 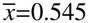, 95% CI: [0.540, 0.550], *p*=0.001; trained on DMT and tested on breathwork, 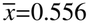, 95% CI: [0.553, 0.558], *p*=0.001. Equivalent results were obtained using both DMT and RS data (trained on breathwork, tested on DMT+RS: 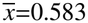, 95% CI: [0.576, 0.590], *p*=0.001; trained on DMT+RS, tested on breathwork: 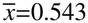, 95% CI: [0.541, 0.544], *p*=0.001). This suggests that psychedelic-like experience states within both breathwork and DMT may have a shared neural profile (Figure 4B).

## DISCUSSION

This study presents a novel neurophenomenological approach to analysing potential convergent neural correlates of ASCs using data-driven phenomenological clustering. Broadly, it was found that (i) data-driven clustering extracted psychedelic phenomenological dynamics induced by DMT, (ii) in univariate analyses, information theoretic neural features (LZc and permutation entropy) were most consistently associated with phenomenological changes across ASCs, (iii) phenomenological clusters could be decoded at the multivariate level across ASCs, with permutation entropy most consistently contributing to decoding accuracy across ASCs (with oscillatory features leading in DMT), and (iv) there were small but significant cross-decoding effects when training on one dataset and testing on the other. These results broadly highlight the overlap in the neurophenomenological state-space of DMT and breathwork, and provide a novel multivariate methodological approach to bridging the gap between distinct states of consciousness.

### The multidimensional nature of DMT-induced psychedelic experiences

Data-driven clustering of TET data from the DMT study extracted phenomenological clusters that loaded heavily onto the psychedelic state; the RS condition was solely associated with cluster two, whereas cluster one was more prevalent both within the first 10 minutes of the DMT condition, and within the high (40 mg) dose. As in Lewis-Healey et al. (2024), this simplistic data-driven approach produced multidimensional contents of consciousness that provided an overview of the experientially altered state induced by DMT that also mapped on to the experimental design. This approach further highlights a coarse-grained yet effective way to separate and investigate subjective experiences of interest without bearing assumptions about the dynamics of the experience. For example, researchers may infer that the strongest experiences are found within the first 10 minutes of the DMT condition; however, the data-driven clusters highlight that the phenomenological dynamics are dose and subject-dependent (Figure 2C). Phenomenological clustering is therefore useful to parse experiences in a more idiosyncratic and subject-dependent manner, rather than tied to broad group-level assumptions.

The TET dimensions that most strongly differed between clusters in DMT were General Intensity, Elementary Imagery, Emotional Intensity, Disembodiment, and Complex Imagery, again highlighting that the clusters represent psychedelic and non-psychedelic phenomenology, as these dimensions load heavily onto previously cited subjective experiences induced through DMT (Lawrence et al., 2022; Luan et al., 2024; Michael et al., 2021, 2023; Timmermann et al., 2023b, 2019). Interestingly, Bliss and Pleasantness were the only dimensions that did not significantly differ between phenomenological clusters. This could be explained by the fact that Bliss and Pleasantness are significantly higher than RS averages towards the end of the DMT dose condition at the group-level (Lewis-Healey et al., 2026b, Figure 3), and therefore may be anti-correlated with the hallmark effects of psychedelics (e.g., visual hallucinatory dimensions). The potential heterogeneity of positive valence states during DMT may contribute to the fact that Bliss and Pleasantness were not associated with the pharmacological peak of the DMT experience.

### The univariate neurophenomenology of breathwork

Moving towards the comprehensive neurophenomenology of breathwork, it appears that the induced altered state leads to an increase in permutation entropy features across all embedding (*τ*) values, as well as robust increases in Lempel-Ziv complexity and decreases in aperiodic features. Slight decreases in oscillatory delta were also found, as well as decreases in wPLI-*θ*. These results may be contextualised within seminal studies on EEG and hyperventilation. A variety of studies have found that hyperventilation induces EEG slowing (i.e., slow-frequency activity increasing in amplitude; Gotoh et al., 1965; Kennealy et al., 1986; Son et al., 2012). This is contrary to our findings, where we find a reduction in delta oscillatory power, and a reduction in slow-frequency aperiodic activity within the psychedelic-like cluster. Taking a neurophenomenological stance, we highlight that differences between the clusters appear to hinge on the multidimensional quality of psychedelic-like experiences (higher Bliss, Spiritual Experience, Clarity, Insightfulness, and Emotional Intensity), with the psychedelic-like cluster appearing more frequently during the intense portions of the breathwork protocol (as previously reported in Lewis-Healey et al., 2024). Indeed, we also find this alignment of phenomenology to the experimental design within the DMT dataset, with the psychedelic-like cluster more likely to emerge during both the 40mg dose, and the first 10-minutes of the session. All of this illustrates how neurophenomenology can tease out nuanced findings that would otherwise be missed or unexplained by traditional state-based analyses (Lutz and Thompson, 2003).

### Information theory metrics are most consistently distinct between phenomenological clusters across DMT and breathwork

Across both ASCs, information theory markers were most consistently distinct between phenomenological clusters within univariate analyses (Figure 3D). A large body of work has found that neural complexity/entropy can robustly discriminate between states of consciousness (e.g., Casali et al., 2013; Pascovich et al., 2022; Sarasso et al., 2015, 2021). Further, similar to our findings, information theoretic neural measures (specifically permutation entropy) were most strongly predictive of consciousness across a range of atypical cortical dynamics due to genetic disorders (Frohlich et al., 2022). However, this previous work has attempted to classify states of consciousness versus unconsciousness, unlike the current study, which attempts to uncover the convergent neural signatures of experience during ASCs. Building on previous work, we suggest that permutation entropy (and Lempel-Ziv complexity) are strongly associated with the data-driven experiential contents of consciousness induced through pharmacological and non-pharmacological means. These findings have theoretical implications regarding how information in the brain is related to subjective experience (e.g., Carhart-Harris et al., 2014; Tononi et al., 2016). Between ASCs, however, we find subtle univariate distinctions between the neural correlates of contents generated by these states. For example, permutation entropy (*τ*=8) decreased within the DMT-induced psychedelic-like cluster, yet increased in the breathwork-induced psychedelic-like cluster. A decrease in permutation entropy (*τ*=8) may be indicative of an increase in amplitude of slow-frequency activity (highlighted within Lewis-Healey et al., 2026b), a potential unique neural marker of DMT-induced phenomenology (Frohlich et al., 2021; Pallavicini et al., 2021; Timmermann et al., 2019) characterised by environmental disconnection yet a preservation of rich and complex subjective experience (Michael et al., 2021, 2023). This is contrary to other findings highlighting that an amplitude increase in slow-frequency activity is indicative of unconscious states (Colombo et al., 2023, 2019; Purdon et al., 2013). However, it should be noted that permutation entropy metrics are indexing patterns directly from the EEG activity, rather than inferring sinusoidal or aperiodic processes, as spectral markers index. The direct comparison between slow-frequency oscillatory or aperiodic changes and changes in the uncertainty of EEG activity is therefore speculative due to these distinct computations across families of neural markers. We highlight, therefore, that the strength of this current analysis is in its nuanced multidimensional approach. This is parallel to the notion that multidimensional tests are required to more accurately distinguish conscious states (Sergent et al., 2017). We again propose that integrating multidimensional analyses of neural dynamics into experimental work provides more rigorous insights into the neurophysiological basis of ASCs.

### Multivariate brain and phenomenology relationships in DMT and breathwork

We also found that phenomenological clusters could be successfully decoded through multivariate neural information, further supporting the notion that clustering methods applied to subjective experience data provides additional explanatory power compared to categorising neural data based on the state of consciousness (Jachs, 2021; Lewis-Healey et al., 2024). Convergent with the univariate analysis, we found that permutation entropy features are most consistently associated with the experiential contents induced through pharmacological and non-pharmacological means. Interestingly, however, the decoding PFI values differed somewhat between datasets; oscillatory features were most strongly contributing to decodability in DMT, with significantly higher values than permutation entropy, whereas oscillatory features contributed the least to decodability within breathwork. The univariate results corroborate this: only delta was significantly different between clusters within breathwork (alpha did not survive FDR correction), whilst reductions in oscillatory alpha power was an extremely strong feature of psychedelic phenomenology within DMT. Interestingly, a recent preprint found that reductions in oscillatory alpha power were associated with experiential changes during a high-ventilation breathwork session in experienced practitioners using high-density EEG (Porter et al., 2026). This demonstrates the utility of lab-based EEG equipment, and the necessity of corroborating the current body of evidence in larger-scale studies to evaluate both the similarities and distinctions in neural profiles across psychedelics and breathwork.

### The neurophenomenological overlap between DMT and breathwork

Remarkably, we found significant effects of cross-decoding (training on one dataset, and testing on the other). That is, there appears to be a shared neural profile of psychedelic-like phenomenology within both breathwork and DMT. This is in spite of distinct EEG setups, participants, experimental designs, and a small number of overlapping electrodes included in the decoding analysis protocol. It is important, however, to highlight two things. First, it appears that the neural changes associated with phenomenological shifts across ASCs are subject-dependent, as cross-decoding was only significant through baseline-correction. However, this may be expected, particularly within the breathwork dataset, which exhibits a complex longitudinal and repeated-measures design, with EEG systems administered at-home by the participants. Due to this, there may be high inter- and intra-subject variance at the neural level. Baseline-correcting data is a standard procedure to mitigate the impact of this variance to evaluate group-level effects (Kessler et al., 2025; Tanner et al., 2016), and, indeed, we see the effects of baseline-correction within the decoding results (phenomenological clusters could not be decoded from raw neural features in breathwork within-dataset decoding). Second, the phenomenological dimensions used in both studies were relatively distinct, with only four overlapping constructs (Anxiety, Emotional Intensity, Bliss, (Dis)embodiment). Crucially, these overlapping dimensions did not follow a cohesive pattern across clusters and ASCs; Anxiety, for example, was higher in cluster two compared to cluster one for breathwork, with the opposing pattern in DMT. We therefore emphasise the distinct phenomenology that can emerge as induced by breathwork or DMT, with clustering a useful method to summarise a multidimensional substate of experience that may be somewhat *distinct* across ASCs, yet share a convergent associated neural profile. This neural profile can succinctly be described as a broad change in information dynamics, with nuance across breathwork and DMT that could be parsed out with more complex information decomposition methodologies (as in Blackburne et al., 2026).

Extrapolating the notion that there is a shared neurophenomenology across breathwork and DMT, and building on recent work finding this overlapping space between breathwork and psychedelics more broadly (Bahi et al., 2024; Havenith et al., 2025; Porter et al., 2026; Puente et al., 2014; Rock et al., 2015) we may consider that breathwork could be a useful ASC with clinical potential (Fincham et al., 2026a), much like psychedelics (e.g., Korthuis et al., 2026; Robison et al., 2025). Further, it has been shown that acute LZ complexity increases during the psychedelic state are associated with subsequent increases in wellbeing (Lyons et al., 2026). We strongly encourage future researchers to explore the use of breathwork within clinical paradigms, as, due to its inexpensiveness and accessibility, it may mitigate the issues of scalability and cost associated with psychedelic-assisted therapy. Further, if indeed breathwork can induce psychedelic-like states, but through different pathways such as hypercapnia (Havenith et al., 2025) or hypoxia (Lewis-Healey et al., 2024) rather than 5-HT_2*A*_ receptor agonism, then breathwork may be a useful modality to disentangle the potential clinical effects of psychedelics isolated to the biological action of the molecules themselves (Kuypers, 2026). Within these proposed trials, we recommend utilising a mechanistic neurophenomenology, to explore which neural and experiential changes may be associated with long-term positive changes in wellbeing and mental health across- and within-subjects, illuminating the way towards precision medicine.

### Limitations

Several limitations of the study should be mentioned. First, different EEG hardware setups were used between these datasets, with low-density portable EEG headsets used within the breathwork study (Arnal et al., 2020). While preprocessing pipelines were adapted to maximise convergent EEG signals between the two datasets, the small cross-decoding effects may be attributed to these distinct EEG setups. Moreover, EMG and respiratory artifacts can not be ruled out, and so should be replicated with convergent ASC datasets using high-density EEG in combination with time-resolved phenomenological methodology (although our neurophenomenological findings for breathwork have been supported by a recent preprint; Porter et al., 2026). Second, to minimise model complexity and maximise interpretability, only global neural features were included in the aforementioned analyses. Including additional spatiotemporal neural signatures within future analyses may provide additional explanatory power when discriminating the contents of consciousness. Finally, the DMT dataset was relatively small for purposes of multivariate decoding. Future research should include robust sample sizes of psychedelic interventions (e.g., Stoliker et al., 2025), which may be achieved through multi-site collaborative studies.

### Conclusion

In sum, our data provides a comprehensive investigation into the neurophenomenology of two distinct ASCs. Permutation entropy metrics were most consistently predictive of phenomenological clusters in univariate analyses and multivariate decoding across both ASCs, highlighting suitable neural measures to successfully discriminate states and contents of consciousness in future studies. Cross-decoding across ASCs revealed an overlapping multivariate neural profile predictive of psychedelic-like phenomenology, broadly and succinctly summarised as a shift in neural information dynamics, further lending support to the idea that breathwork has an overlap with psychedelic states. Our results have implications for the neuroscience of consciousness, with particular importance for the study of ASCs where subjective experience is rich, dynamic, and complex. We suggest that integrating EEG data with sophisticated phenomenological methodologies – that is more representative of subjective experience itself – within future studies of phenomenologically rich ASCs is paramount to advance the neuroscience of consciousness.

## METHODS

### Participants

We combined datasets from two distinct studies (Lewis-Healey et al., 2026b, 2024) that used similar neurophenomenological methodologies, combining Temporal Experience Tracing (TET) with electroencephalography (EEG). One dataset utilises high-ventilation breathwork (from here on referred to simply as breathwork) to induce an altered state of consciousness (ASC). This dataset used a within-subject repeated-measures design, where participants completed a breathwork session at home every day for 28 days, whilst wearing an EEG headset to record the acute neural effects. From this dataset, 14 participants overall contributed 202 sessions to the current neurophenomenological analysis. More information about the experimental design can be found in Lewis-Healey et al. (2024). The opposing dataset utilises the psychedelic N,N-Dimethyltryptamine (DMT) to induce an ASC in a naturalistic within-subject dose-dependent design, whereby participants received either a medium (20mg) or high (40mg) dose of DMT in separate sessions in a counterbalanced order, with sessions at least two-weeks apart. After EEG preprocessing, 19 participants contributed 35 sessions worth of data; two sessions from the DMT condition, and one from the RS condition were excluded from the EEG analysis due to over 50% of the epochs removed or high amplitude noise for the duration of the recording. Comprehensive information about this dataset and previous findings can be found in (D’Amelio et al., 2026; Lewis-Healey et al., 2026b).

### Experimental design

For both datasets, participants wore EEG headsets during the ASC intervention to record neural activity. Succeeding this, participants rated their experience dynamics on a range of relevant phenomenological dimensions using TET. TET is a retrospective yet time-resolved phenomenological methodology that has been used to rate subjective experience changes during ASCs (Chandia-Jorquera et al., 2026; D’Amelio et al., 2026; Jachs et al., 2022; Lewis-Healey et al., 2026a), in chronic pain (Niedernhuber et al., 2024), and to map performance under different arousal levels (Holgado et al., 2024, 2025). The advantage of TET is that it produces multidimensional time-series of subjective experience, which can be easily associated with neural data. Each dataset used a repeated-measures within-subject design. However, the breathwork dataset utilised at-home portable EEG headsets (Arnal et al., 2020), with participants instructed to complete one breathwork session a day for 28 days, whilst wearing the EEG headset and completing TET. For the DMT dataset, participants completed two sessions at least two-weeks apart, and in each session they received a different dose of DMT (medium [20mg] or high [40mg]) that the participants inhaled (smoked as freebase in a single prolonged inhalation). A comprehensive overview of the experimental design procedures for both studies can be found in previous publications (Lewis-Healey et al., 2026b, 2024).

### TET data preprocessing

For both datasets, TET data were converted to vectors using a semi-automatic custom MATLAB script. The script converted the image coordinates of the TET data to graph coordinates, based on the orientation of the x and y axes. Each phenomenological dimension was manually checked to ensure the vectors were similar to the TET traces themselves. After conversion, each phenomenological dimension was concatenated in a column-wise fashion, creating a XxN TET matrix for each breathwork session, where N is the corresponding number of data points generated for that session, and X is the amount of phenomenological dimensions for that study. 14 dimensions were collected for the breathwork dataset, with each TET datapoint representing 28s of data. Fifteen phenomenological dimensions were collected for the DMT dataset, with each TET datapoint representing 30s of data.

### EEG preprocessing

The breathwork dataset used a low-density portable seven-channel Dreem EEG headband (Arnal et al., 2020) with a sampling rate of 250Hz. The DMT dataset used a BrainProducts 32-channel BrainAmp system with a sampling rate of 250Hz. EEG data from both datasets were high-pass filtered at 1Hz, and low-pass filtered at 35Hz. This was the same filtering parameters as in (Lewis-Healey et al., 2024), and were applied to maintain spectral similarity between the two datasets. For the DMT dataset, the filtering parameters were applied to data that were already preprocessed as in (Lewis-Healey et al., 2026b). For the breathwork dataset, four scalp electrodes (F7, F8, O1, and O2) were reconstructed from the Dreem headband’s native bipolar channel derivations. Setting F7 as an arbitrary zero reference, the potentials at F8, O1, and O2 were algebraically recovered from linear combinations of the bipolar derivations. The four reconstructed electrodes were then re-referenced to their own common average. This updated re-referencing was applied to previously preprocessed (epoched, artifact-rejected) data from (Lewis-Healey et al., 2024). Breathwork EEG data were divided into four-second epochs, whereas DMT EEG data were divided into five-second epochs.

### EEG feature extraction

A number of features from the EEG data were computed. The neural features included in the analysis are subsumed under three distinct families: Information theory (Lempel-Ziv complexity, permutation entropy), Spectral (oscillatory power in the canonical frequency bands [*δ*:1-4Hz, *θ*: 4-8Hz, *α*: 8-13Hz, *β*:13-30Hz], and aperiodic components [offset and exponent]), and Connectivity (weighted symbolic mutual information [wSMI] with embedding delays (*τ*) of 1, 2, 4, and 8, and weighted phase lag index [wPLI] in the canonical frequency bands). A comprehensive list and abbreviations can be found in Table S2, whilst a comprehensive overview of each neural feature’s computation can be found in (Lewis-Healey et al., 2026b). These EEG features were computed on the above preprocessed breathwork and DMT data.

### Phenomenological clustering

*K*-means clustering was applied to the TET data from both datasets, to elucidate psychedelic(-like) and non-psychedelic phenomenological clusters. Within the breathwork dataset, the same phenomenological clusters were used as in Lewis-Healey et al. (2024). Novel phenomenological clustering was therefore applied to the DMT dataset. *K*-means clustering (Likas et al., 2003) was applied on the phenomenological DMT TET data, with both the resting-state (RS) and DMT-state phenomenological data included. The Calinski-Harabasz criterion was used to evaluate the optimal number of clusters. As the clustering solution depends on the initiation point of the centroids, the algorithm was replicated 1,000 times with randomly chosen initiation points. The resulting clusters with the lowest sum of squared distances were subsequently chosen.

### Univariate statistical analysis

To assess the phenomenological dimensional differences between each cluster of the DMT data, 15 linear mixed models were computed. To test whether any phenomenological cluster was associated with the DMT-state, likelihood odds ratios were computed for: (i) the likelihood of each cluster to appear in the DMT vs. RS conditions, (ii) the likelihood of each cluster to appear in the high-dose vs. low-dose, and (iii) the likelihood of each cluster to appear in the first half of the DMT condition, subdivided by dose.

Likelihood odds ratios were computed by dividing the total frequency of Cluster One by the total frequency of Cluster Two for each scenario specified above. 95% confidence intervals were computed through bootstrapping the sample and computing the odds ratio on the subset, repeating this 1,000 times and computing the standard error of the odds ratio.

Linear mixed models were also used to statistically analyse neural differences between clusters, representing the univariate neurophenomenological analysis. Each neural feature was similarly scaled, with mean of 0 and variance of 1. By doing so, the outputs of the mixed models are comparable, with the coefficients an estimate of effect size (Lorah, 2018).

An exemplary formula for a linear mixed model applied to the breathwork dataset is “global_alpha ~cluster + (cluster | subject:week:session)”. An exemplary formula for a linear mixed model applied to the DMT dataset is “global_alpha ~ cluster + (cluster | subject:session)”.

These formulas are reflective of the experimental designs of each study. To simplify the interpretation of the analyses, only mixed models with the global neural features are presented. For a summary of results using only F7, F8, O1, and O2 electrodes for the DMT dataset, see Figure S1.

All linear mixed models were false-discovery rate (FDR) corrected (Benjamini and Hochberg, 1995). Linear mixed models were computed with MATLAB (The Mathworks Inc., 2022).

### Multivariate decoding of phenomenological clusters

To complement the above univariate neurophenomenological analysis, phenomenological clusters were decoded using gradient-boosted decision trees (XGBoost; Chen and Guestrin, 2016)^3^, chosen due to its native handling of missing values, and its ability to capture non-linear interactions between neural features. Multivariate decoding was used to predict which data-driven subjective experience state (i.e., phenomenological cluster) a participant was in at a given time based on all 19 global neural features.

### Within-subject baseline correction

To determine whether cluster-based differences in multivariate neural signatures were subject-specific, each neural feature was baseline-corrected within every Subject × Session block (Subject × Week × Session for the breathwork dataset, which spanned multiple weeks) prior to decoding. For the breathwork dataset, the baseline reference was the mean of that session’s introduction condition epochs (i.e., phase of the breathwork practice with no instruction to the modulation of the breath, found at the beginning of every session. For more information about the conditions within the breathwork session see Lewis-Healey et al., 2024). For the DMT dataset, the reference was the mean of that session’s resting-state (RS) epochs. In both cases, every row in the block (feature *f*, row *i*) was corrected as

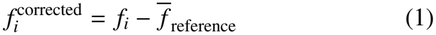

where 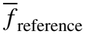 is the session-specific reference mean for that feature. Because the DMT dataset’s RS epochs were used as a within-block reference in this way, two variants of the DMT dataset were carried through the remainder of the analysis: *DMT-only*, in which RS rows were discarded after correction (the classifier predicts the phenomenological cluster reached during the DMT-state itself), and *DMT*+*RS*, in which corrected RS rows were retained as additional classifiable rows. RS epochs are exclusively members of Cluster Two (see Clustering Section), so the *DMT*+*RS* variant risks the classifier partly exploiting the separation between the drug and resting states rather than phenomenology within the drug state; both variants are therefore reported for comparison (see Supplementary Figure S2 for *DMT*+*RS* findings), with DMT-only treated as the more conservative estimate.

### Model architecture, hyperparameter tuning and training procedure

A single hyperparameter configuration was tuned per dataset (*breathwork*; *DMT-only*; *DMT*+*RS*) and reused across every decoding analysis reported below, rather than tuning separately per analysis, so that differences in decoding performance could not be attributed to differences in model configuration. Hyperparameters were optimised with Optuna’s tree-structured Parzen estimator sampler (Akiba et al., 2019) over a discrete grid (see Table S3).

The tuning objective used a leave-3-subjects-out (L3SO) structure: across 10 repeated folds, three subjects were held out, the remaining subjects’ data were split into a training and validation set via a session-disjoint group shuffle-split, and the objective for each trial was

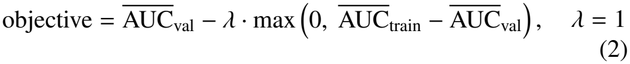

averaged across the 10 folds, so that trials with a large train–validation gap were penalised directly rather than merely logged. The held-out 3 subjects’ AUC was recorded for every trial as an approximately unbiased generalisation check, but was not used to select the winning trial. 80 trials were run per dataset.

Class imbalance within each training fold was corrected via a fold-specific `scale_pos_weight` (the ratio of negative to positive class counts in that fold’s training data).

To facilitate cross-dataset comparison, the input features were restricted to global averages across the four common electrodes across datasets; F7, F8, O1, O2.

### Cleaning and missing neural feature values

Within each subject, values more than 2.5 standard deviations from that subject’s mean were replaced with missing values, but were not subsequently imputed, as gradient-boosted trees can handle missing values (Chen and Guestrin, 2016).

### Assessing decoding capacity

Decoding capacity was assessed via repeated L3SO folds: across 200 repeated folds, 3 subjects were held out, a model was fit on the remaining subjects using that dataset’s tuned hyperparameters, and AUC was computed on the 3 held-out subjects.

### Null models and permutation significance testing

Chance-level decoding was estimated empirically rather than assumed to be AUC = 0.5. For each of 1,000 permutations, the cluster label was shuffled *within* each session’s block, preserving each session’s class balance and epoch count yet destroying the epoch-level association between neural features and cluster label. A subset of the same L3SO fold partitions used for the real analysis was then re-scored on the shuffled labels, so that the null distribution and the observed distribution were built from identical subject compositions. A one-tailed permutation *p*-value was computed as:

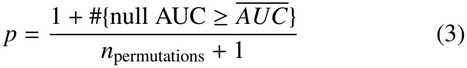

where 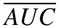 is the average AUC value.

### Permutation feature importance

To determine how each neural feature contributed to decoding accuracy, we applied permutation feature importance (PFI)^4^, whereby features were shuffled in six family-level blocks (LZc, permutation entropy [PE], oscillatory, aperiodic, wPLI, wSMI) rather than individually, and importance was quantified as the drop in AUC after shuffling relative to the unshuffled baseline. Here, PFI was computed with the L3SO decoding folds: for every fold and fitted model, each feature block was shuffled 100 times on that fold’s held-out data, and the fold-averaged AUC drop was recorded as one independent PFI observation per group per fold.

Levene’s test was used to assess homogeneity of variance across the six groups’ fold-level PFI distributions, followed by a Kruskal–Wallis test across all six groups. Where the Kruskal–Wallis test was significant, pairwise Mann–Whitney *U* tests compared each of the remaining five groups against PE, as we hypothesised that PE features would be most strongly associated with decoding accuracy. Each test was Bonferroni-corrected across the five comparisons.

### Multivariate cross-decoding

We also explored whether phenomenological clusters could be decoded above chance in one dataset when the classifier was trained on the opposing dataset (i.e., cross-decoding). If decoding accuracies are above chance, this strengthens the notion that there is a neurophenomenological overlap across breathwork and DMT. For all cross-decoding analyses, the same hyperparameter tunings were used for the training (source) dataset, to prevent any variability in decodability being assigned to model parameters. For a given cross-decoding analysis, each of 200 folds held out three subjects from the training data (e.g., breathwork) to train the model, and then tested on the whole opposing dataset (e.g., DMT). Null AUC distributions and significance testing for each cross-decoding analysis was computed as above. Cross-decoding was applied as: trained on breathwork, tested on *DMT-only*; trained on breathwork, tested on *DMT*+*RS*; trained on *DMT-only*, tested on breathwork; trained on *DMT*+*RS*, tested on breathwork. For parsimony, we primarily report the results for DMT-only.

### Hypotheses

All hypotheses for the current study were preregistered on the Open Science Framework (https://osf.io/aydqt/). For the phenomenological clustering analysis, we expected that (i) k-means clustering on the DMT TET data would extract two phenomenological clusters, (ii) one phenomenological cluster would be psychedelic-like, with significantly higher visual hallucinatory dimensions, General Intensity, and Temporality, and (iii) the psychedelic-like cluster would be most strongly associated with the 40mg condition and the first 10-minutes of the DMT session.

For the mixed modelling approach, we anticipated that information theory and aperiodic neural features would be most significantly different between clusters in the breathwork data, whereas oscillatory markers would not yield significant differences. Based on Lewis-Healey et al. (2026b), we also hypothesised that PE and oscillatory alpha power would be most significantly different between clusters in the DMT data, and wSMI to be more predictive of clusters than wPLI. We also anticipated that spectral markers would be more predictive of clusters within the DMT dataset.

Within the multivariate decoding approach, we broadly hypothesised that phenomenological clusters could be successfully decoded by neural features, with higher decoding accuracy within the DMT dataset. Further, we anticipated that PE markers would be the most predictive of phenomenological clusters across both datasets. Finally, we expected that phenomenological clusters could be cross-decoded above chance.

### Software and analyses

Statistical and signal processing analyses were performed using MATLAB (The Mathworks Inc., 2022) and Python (3.11.8).

## Contributions

ELH: Conceptualization, Methodology, Software, Validation, Formal analysis, Investigation, Data curation, Writing - original draft, Writing – review & editing, Visualization, Project administration, Funding acquisition; TD: Investigation, Writing – review & editing; GF: Writing – review & editing; CP: Investigation, Writing – review & editing, Project administration; FC: Investigation, Writing – review & editing; LADLF: Investigation, Writing – review & editing; DC: Investigation, Writing – review & editing; SM: Investigation, Writing – review & editing; NB: Investigation, Writing – review & editing; ET: Investigation, Resources, Writing – review & editing, Project administration; RL: Writing – review & editing, Supervision; PM: Methodology, Writing – review & editing, Supervision; TB: Conceptualization, Methodology, Resources, Writing - review & editing, Supervision, Project administration, Funding acquisition.

## Ethics declarations

For the breathwork dataset, the experimental protocol was approved by the Cambridge Psychology Research Ethics Committee. For the DMT dataset, the study was approved by the Committee for Research Ethics at the “Jose Maria Ramos Mejia” General Hospital (Buenos Aires, Argentina). All participants provided written informed consent prior to participation, and both studies were conducted in accordance with the Declaration of Helsinki.

## Data availability

The DMT dataset (EEG, physiology and TET) is available on Zenodo (10.5281/zenodo.23111171). The breathwork dataset is available upon reasonable request to.

## SUPPLEMENTARY METHODS

### Deviations from the preregistration

All hypotheses and the primary analysis plan were preregistered on the Open Science Framework (https://osf.io/aydqt/). The analyses reported here deviate from the preregistration in three respects and are detailed below. In each case the deviation concerns the multivariate decoding pipeline; the phenomenological clustering and univariate mixed-model analyses followed the preregistered plan.

#### Choice of decoding model: XGBoost instead of a multilayer perceptron

The preregistration specified a multilayer perceptron (MLP) as the multivariate decoding model. We instead used gradient-boosted decision trees (XGBoost; Chen and Guestrin, 2016). XGBoost was selected because of its comparatively lower risk of overfitting, its native handling of missing values (relevant given that outlying values were set to missing rather than imputed), and its ability to capture non-linear interactions between neural features.

#### Feature importance: permutation feature importance instead of model weights

The preregistration specified assessing feature contributions using the weights of the trained model. We instead used permutation feature importance (PFI), computed on held-out data for six family-level feature blocks (LZc, permutation entropy, oscillatory, aperiodic, wPLI, wSMI). PFI was preferred as a more directly interpretable and model-agnostic measure of each feature group’s contribution to decoding performance, and because the preregistered weight-based approach is not directly applicable once the model class is changed from an MLP to tree-based boosting. Features were permuted in blocks rather than individually to reduce the influence of correlated features within a family, although importance may still be shared between correlated families.

#### Within-subject baseline correction of neural features

The preregistered decoding analysis used the neural features without within-subject baseline correction. When decoding was applied to the raw (uncorrected) features, phenomenological clusters were decodable above chance in the DMT dataset but not in the breathwork dataset, and cross-decoding between datasets did not differ from the null distribution in either direction. We then introduced within-subject baseline correction (subtracting each session’s baseline mean from every epoch; see Methods), which was not part of the preregistered plan. We report the preregistered (raw-feature) results alongside the baseline-corrected results in the main text for transparency.

## SUPPLEMENTARY RESULTS

### Leave-one-subject-out robustness check

As a robustness check on the L3SO results, since its 200 folds are randomly resampled 3-subject-held-out partitions in which any given subject is held out in multiple overlapping folds, we additionally ran strict leave-one-subject-out (LOSO) decoding (reusing the same baseline-corrected features and tuned hyperparameters as the L3SO analysis). LOSO gave results at the group-level consistent with L3SO for both datasets (breathwork: 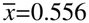, median=0.577, *p*=0.001; DMT, 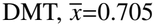, median=0.676, *p*=0.001). (One subject, s20, was excluded from DMT as it had only one phenomenological cluster present for the DMT condition and so could not form a valid LOSO fold). 7/14 breathwork subjects and 11/18 DMT subjects were individually significant against their own per-subject null (1000 permutations each; Table S4). Because LOSO’s folds are exhaustive and non-overlapping, this convergence with L3SO supports the idea that the L3SO significance is not an artifact of its folds sharing subjects. However, we primarily report the L3SO results within the paper due to the very small amount of data that can be used for the DMT dataset within the LOSO approach (which may explain the high variance in AUCs across participants in Table S4).

**Figure S1:**
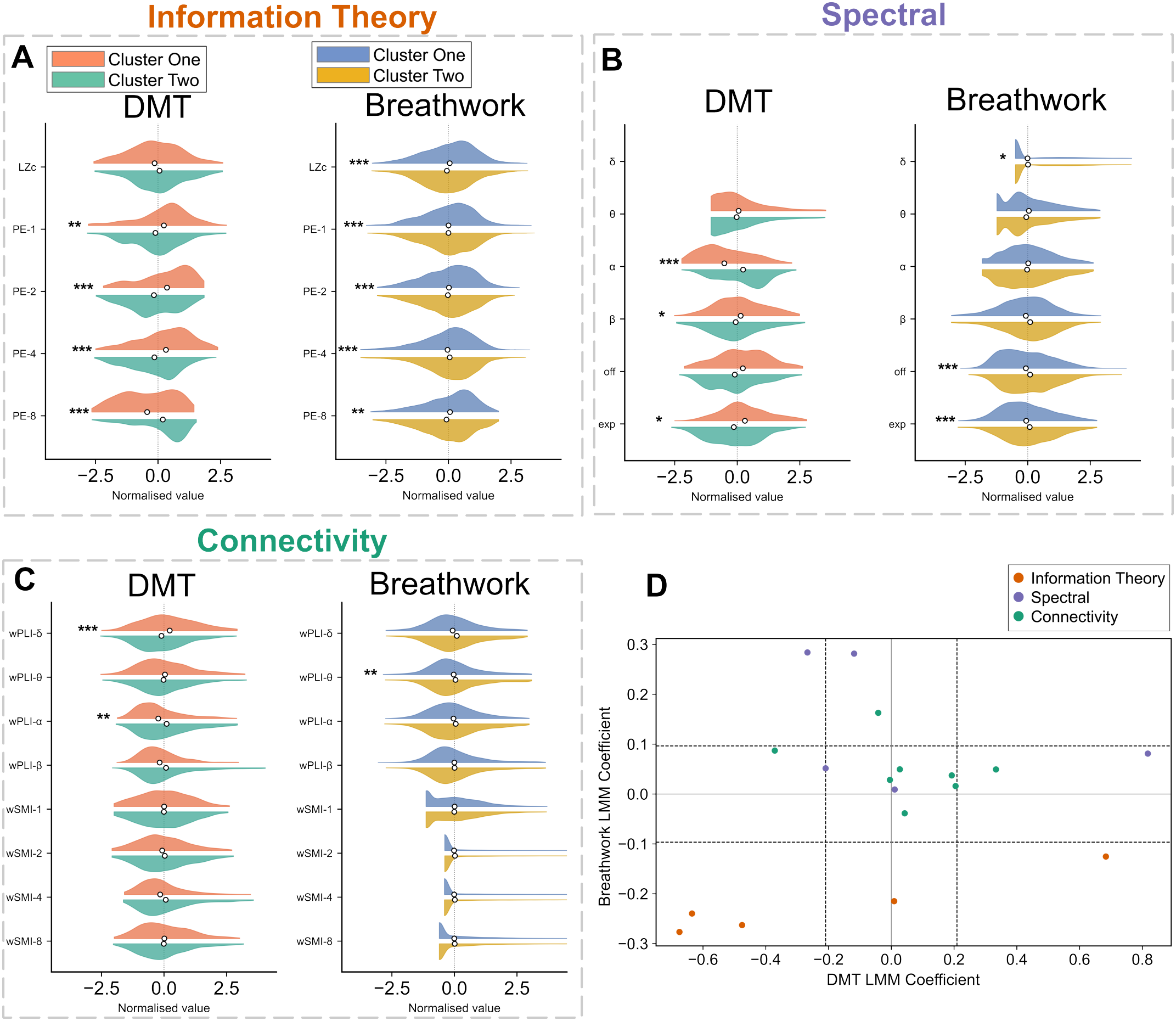
Comparison of univariate neurophenomenology using data from only overlapping electrodes (F7, F8, O1, O2) within the DMT dataset. **(A)** Distributions of cluster assignment for information theory neural features for DMT and breathwork. Significance stars indicate a significant difference between clusters. **(B)** Distributions of cluster assignment for spectral neural features for DMT and breathwork. **(C)** Distributions of cluster assignment for connectivity neural features for DMT and breathwork. **(D)** Scatter plot highlighting the strength of association (via linear mixed model coefficients) of each neural feature, separated by family. *p<0.05; **p<0.01;***p<0.001.

**Figure S2:**
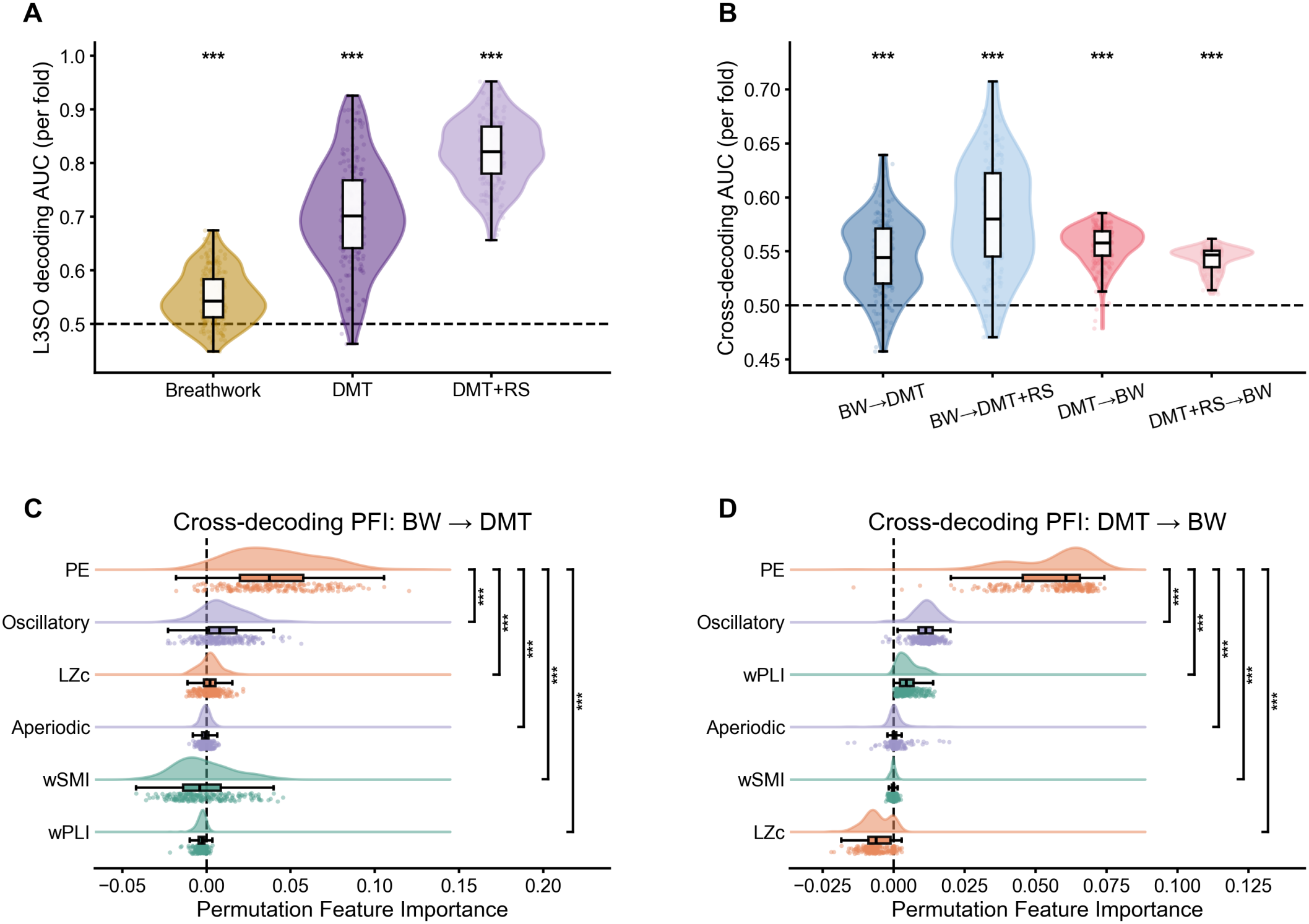
Comparison of multivariate decoding AUCs when including resting-state data in the DMT dataset. **A** L3SO decoding AUCs for breathwork, DMT only, and DMT+RS. Significance stars indicate average value higher than the null AUC distribution. **B** Cross-decoding AUCs for training on breathwork and tested on DMT only and DMT+RS, and vice-versa. Significance stars indicate average value higher than the null AUC distribution. **C&D** Cross-decoding PFI distributions for models trained on breathwork and tested on DMT only (left) and trained on DMT only and tested on breathwork (right). Posthoc tests are reported only for the relationship between PE and other neural features. ***:p<0.001.

**Table S1:** Differences in TET dimension ratings between DMT phenomenological clusters. Negative values = higher in the psychedelic-like cluster. SE=standard error. Degrees of freedom = 2,238.

| TET dimension | Coefficient | SE | *t* | *p* |
|---|---|---|---|---|
| General Intensity | −1.61 | 0.083 | −19.39 | <0.001 |
| Elementary Imagery | −1.61 | 0.104 | −15.44 | <0.001 |
| Emotional Intensity | −1.51 | 0.106 | −14.31 | <0.001 |
| Disembodiment | −1.43 | 0.158 | −9.01 | <0.001 |
| Complex Imagery | −1.41 | 0.145 | −9.70 | <0.001 |
| Temporality | −1.40 | 0.135 | −10.35 | <0.001 |
| Interoception | −1.30 | 0.161 | −8.07 | <0.001 |
| Anxiety | −1.22 | 0.157 | −7.79 | <0.001 |
| Entity | −1.16 | 0.170 | −6.86 | <0.001 |
| Selfhood | −0.98 | 0.173 | −5.66 | <0.001 |
| Unpleasantness | −0.97 | 0.189 | −5.12 | <0.001 |
| Salience | −0.95 | 0.161 | −5.91 | <0.001 |
| Auditory | −0.82 | 0.196 | −4.20 | <0.001 |
| Bliss | −0.33 | 0.170 | −1.94 | 0.052 |
| Pleasantness | −0.003 | 0.165 | −0.02 | 0.98 |

**Table S2:**
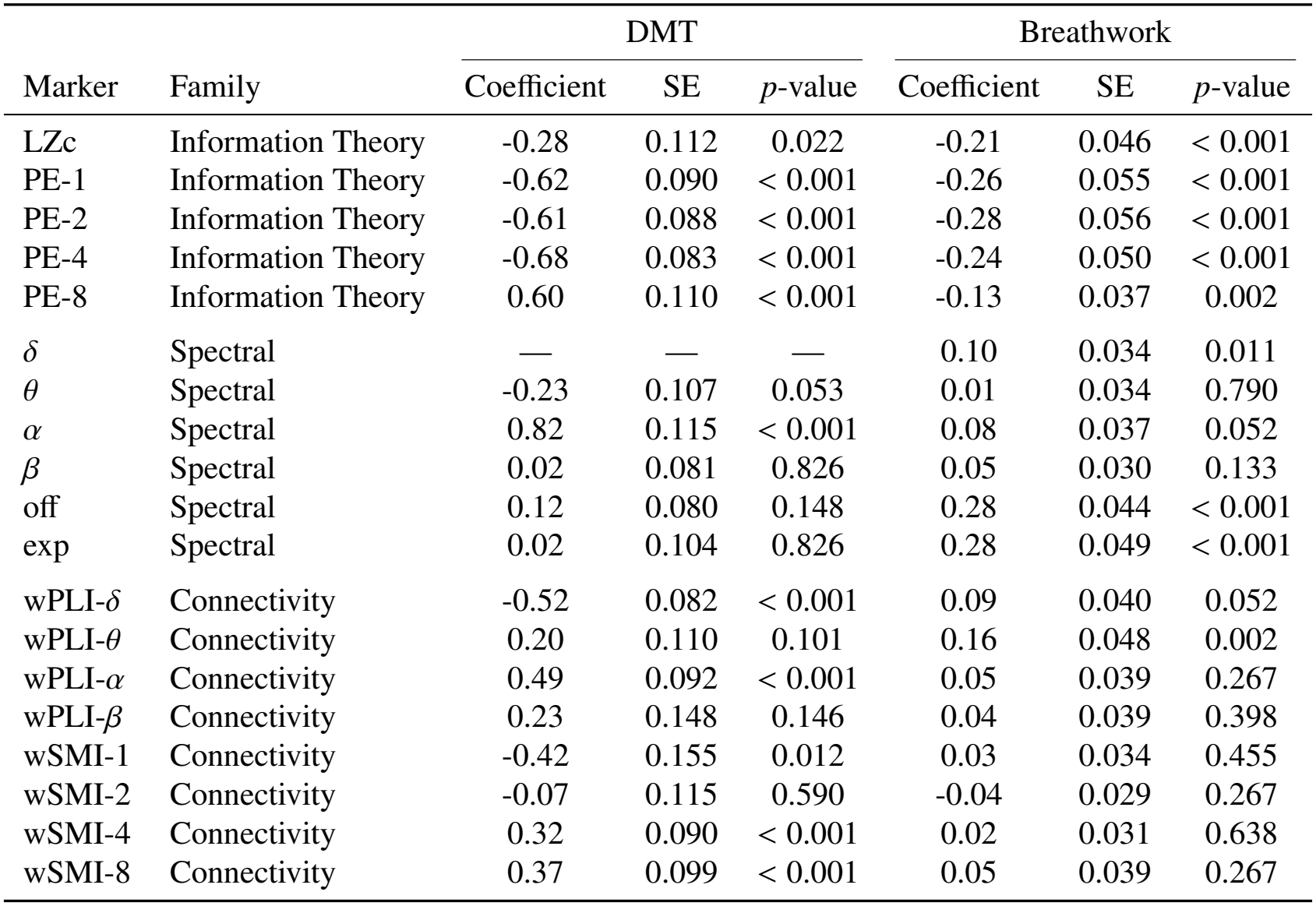
Comparison of neural feature differences between phenomenological clusters across ASCs (global neural features). Negative values = higher in the psychedelic-like cluster. SE = standard error. *p*-values are FDR-corrected.

**Table S3:** Discrete hyperparameter search space for XGBoost Optuna tuning.

| Hyperparameter | Candidate values |
|---|---|
| Number of estimators (*n*<sub>estimators</sub>) | 100, 200, 300, 500 |
| Maximum tree depth (max_depth) | 2, 3, 4 |
| Minimum child weight (min_child_weight) | 2, 3, 5, 10 |
| Learning rate (*η*) | 0.01, 0.03, 0.05, 0.10 |
| Subsample fraction (subsample) | 0.5, 0.6, 0.8, 1.0 |
| Column subsample fraction (colsample_bytree) | 0.2, 0.5, 0.6, 0.8, 1.0 |
| Minimum split loss (*γ*) | 0.0, 0.1, 0.5, 1.0 |
| *L*<sub>1</sub> regularization (reg_alpha) | 0.01, 0.1, 1.0, 2.0 |
| *L*<sub>2</sub> regularization (reg_lambda) | 1.0, 5.0, 10.0 |

**Table S4:**
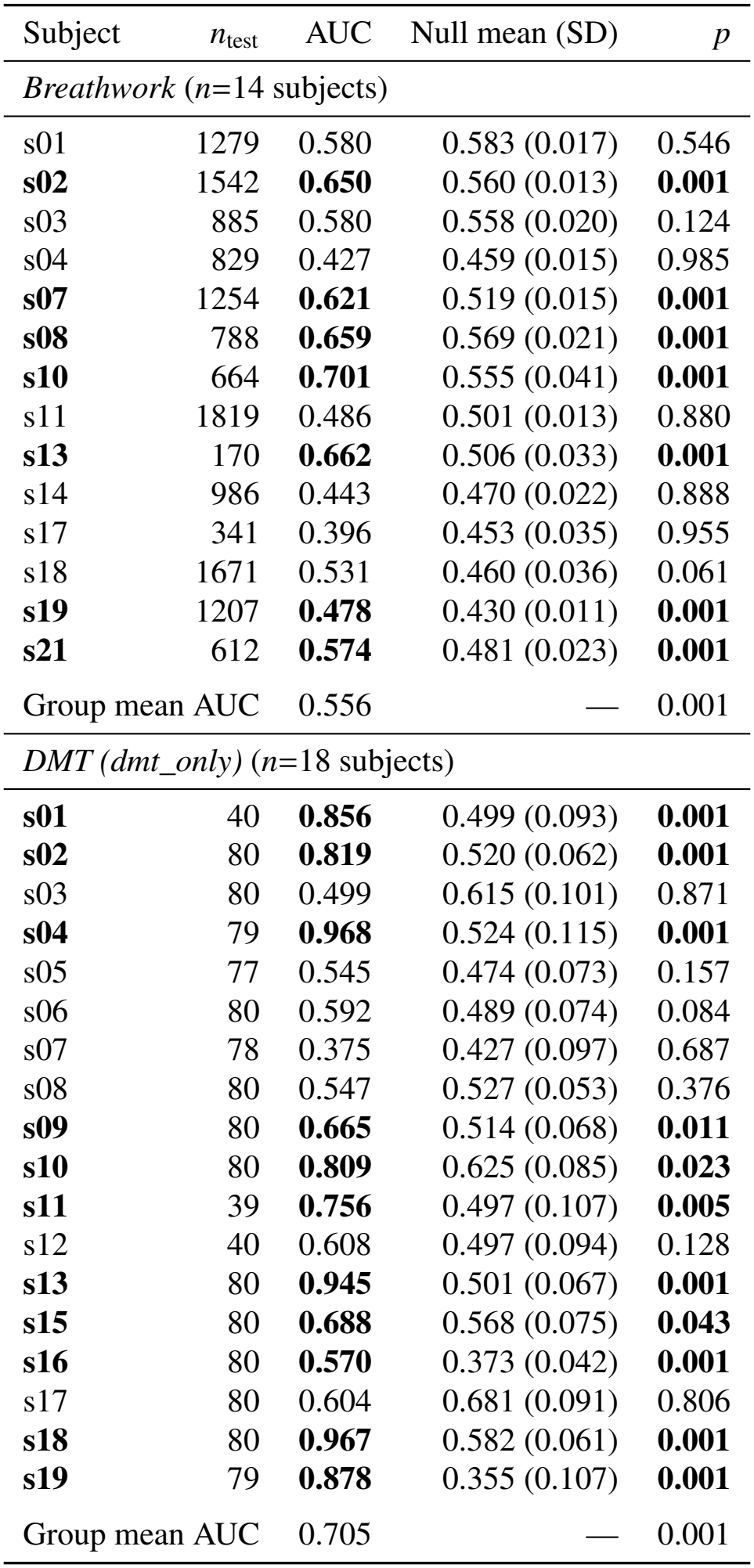
Leave-one-subject-out (LOSO) decoding, per held-out subject (baseline-corrected features). AUC = held-out-subject test AUC; *n*_test_ = number of held-out epochs; null mean (SD) = mean (SD) of that subject’s own null distribution; *p* = one-sided permutation *p*-value (observed vs. that subject’s null). Bold rows are significant at *α*=0.05. For DMT, subject s20 had only a single phenomenological cluster present across its (solely DMT) data and so could not form a valid LOSO fold, and was therefore excluded. Subject labels are distinct across datasets.

## Footnotes

1 For parsimony, we primarily report results only using DMT-state data (i.e., no RS data) for the multivariate decoding, as 100% of the cluster assignment in RS was non-psychedelic. This represents a more conservative assessment of neurophenomenological decoding. Results for the DMT+RS multivariate decoding can be found in Figure S2.

2 This *p*-value reflects the observed AUC exceeding an abnormally low null distribution (null 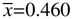, SD=0.007), not evidence of genuine above-chance transfer, and therefore not taken as a positive cross-decoding result.

3 This is a discrepancy from the preregistration. XGBoost was chosen over multilayer perceptrons due to its comparatively lower overfitting risk.

4 We opted to use PFI over weights of the trained model (as outlined in the preregistration) as PFI is a comparatively more interpretable way to measure feature importance

